# Anticipatory gaze control as a principle of active information sampling

**DOI:** 10.64898/2026.12.22.776070

**Authors:** Lynn Schmittwilken, Thomas S. A. Wallis

## Abstract

Eye movements are driven by the properties of the visual input as well as by an agent’s goals. Despite extensive research on where observers look and why, less attention has been paid to how eye movements shape the visual information available for perception beyond determining the next fixation location. By sweeping the visual input across the retina, eye movements transform spatial structure into a spatiotemporal flow. Although we know that eye movements affect visual sensitivity, it remains unclear whether these effects are strategically exploited or incidental. Here, we test whether humans change gaze behavior to optimize visual encoding by dissociating task-driven (anticipatory) and stimulus-driven (reactive) influences. Across multiple sessions, observers (N=15) detected either low (0.1 cpd) or high (10 cpd) spatial frequency gratings at varying contrasts. Stimuli spanned a wide visual angle, so eye movements were not necessary to perform the task. We presented both spatial frequencies in each session, with the target frequency varying across sessions. This design allowed us to disentangle task-driven from stimulus-driven influences on gaze. Saccade amplitudes were strongly shaped by task demands: saccades were larger when detecting low spatial frequencies and smaller when detecting high spatial frequencies. These task-dependent adjustments were particularly pronounced when sensory evidence was weak, suggesting that observers balance the expected information gain from eye movements against the costs of shifting gaze. A computational model formalizing this gain-cost trade-off captures the observed changes in saccade amplitudes and suggests that a fundamental function of eye movements is to anticorrelate the visual input over time. Together, these findings suggest that eye movements are not merely a consequence of visual processing, but a means of actively shaping the information available for perception. Our results establish anticipatory gaze control as a principle of active visual information sampling and highlight the role of self-generated motion for perception.

## Introduction

Vision is often conceptualized as the analysis of static images formed on the retina [1]. Yet biological vision is far from passive [2–4]: humans actively redirect their gaze several times per second, continually changing the visual input with their own eye movements [5, 6] (Fig. 1A). Since the seminal work of Yarbus and Buswell [5, 7], eye movements have been known to reflect properties of the visual input, classically captured by bottom-up visual saliency [8, 9], as well as the goals of an observer [10, 11]. This has led to extensive research on *where* observers look and why, showing that fixation locations reflect an intricate interplay between stimulus properties, task demands and prior knowledge [12–15].

**Figure 1:**
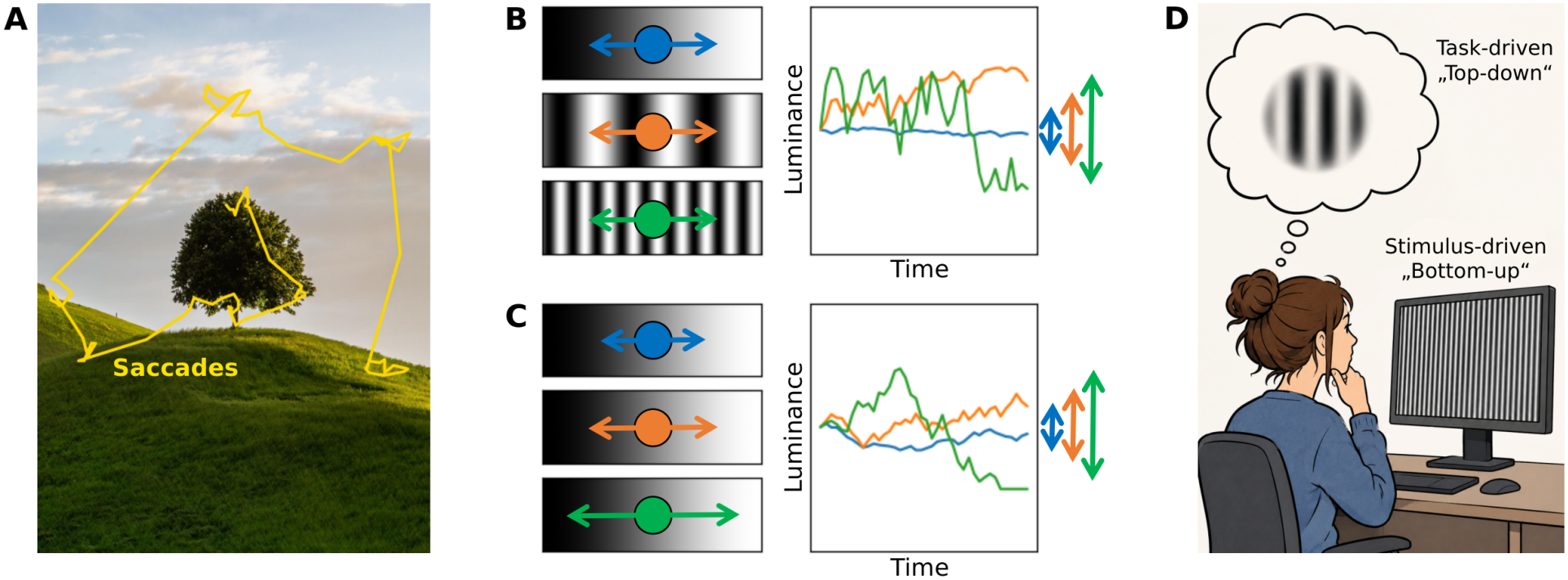
Eye movements reformat the visual input across time. (A) Humans continuously redirect their gaze between regions of interest using saccades of varying amplitudes. (B) Eye movements transform spatial structure into spatiotemporal signals, with the resulting temporal modulation depending on spatial frequency (SF). For stimulus components of different SFs (grayscale image), the same eye movement (span shown by colored arrows) produces stronger temporal modulation for high SFs (green vertical arrow in the right plot). These temporal modulations result in higher luminance contrast over time, making the stimulus easier to detect. (C) To produce comparable temporal modulation for low frequency stimulus components, the agent must make larger eye movements (green arrows). (D) We ask whether observers exploit this reformatting when controlling their gaze. Do they make eye movements according to the SF of the information required by the task (anticipatory), or are saccade amplitudes primarily determined by the SF content of the visual input (stimulus-driven)?

However, an often-overlooked aspect of eye movements is that they do more than simply select the location of the next fixation: they also transform the visual signal itself. By sweeping the visual input across the retina, eye movements convert the spatial structure in the environment into a spatiotemporal signal [16, 17]. This transformation is fundamental to visual processing, which relies heavily on temporal variations in the input, with visual sensitivity diminishing or even vanishing when temporal transients are removed [18, 19]. Since much of the visual environment is static over time [20, 21], eye and body movements are the primary generators of visual transients. Crucially, the temporal modulations generated by these movements are not arbitrary; rather, they depend on the spatial structure of the visual input. Small eye movements generate stronger modulations for fine, high-spatial-frequency (HSF) structures, whereas larger movements are required to produce comparable modulations for coarse, low-spatial-frequency (LSF) structures [22, 23] (Fig. 1B-C). Consistent with this account, empirical findings suggest that instructing observers to make larger eye movements enhances sensitivity to LSFs [24]. Thus, eye movements do not simply relocate the retinal input: their dynamics actively reformat spatial information into spatiotemporal signals, shaping the sensory evidence available for perception.

But do observers spontaneously exploit this spatiotemporal reformatting during natural vision? The clearest evidence that eye movements can influence SF sensitivity stems from laboratory experiments in which observers are explicitly instructed to make saccades of a prescribed amplitude [24]. It therefore remains unclear whether observers naturally use their eye movements to shape the information they receive without external instruction. Meanwhile, research on bottom-up gaze control has shown that observers make larger saccades when freely viewing LSF information [25, 26], which can be accompanied by increased visual sensitivity [27]. However, such stimulus-driven changes in gaze do not necessarily imply that observers exploit the sensory consequences of their eye movements. Indeed, these findings have generally been interpreted in terms of stimulus salience: observers look towards the most salient regions of a scene, which tend to be farther apart in LSF than in HSF scenes. Any resulting increase in visual sensitivity may therefore be incidental rather than reflect a deliberate or adaptive use of eye movements.

The critical question is therefore whether people naturally choose saccade amplitudes that enhance the encoding of task-relevant information, or whether the effects of eye movements on visual sensitivity are merely a byproduct of stimulus-driven gaze behavior (Fig. 1D). If gaze is indeed used to optimize information acquisition, saccade amplitudes should vary with the SF of the observer’s detection target in the absence of external instruction and somewhat independent of the actual stimulus content: *seeking* low SF information should favor larger saccades, whereas *seeking* high SF should favor smaller ones [cf. 23, 28]. Systematically adjusting saccade amplitudes this way would reveal gaze control as an anticipatory strategy for optimally shaping the incoming sensory signal.

Here, we test this prediction by dissociating the SF information that is critical for the task from the SF content of the visual input, allowing us to distinguish top-down, anticipatory from bottom-up, stimulus-driven control of gaze. We find that observers consistently adjust their saccade amplitudes towards those predicted to optimize SF encoding, with larger and more frequent movements for low SFs and fewer, smaller movements for high SFs. Observers select movements that optimize the sensory information for the task, even though eye movements are not required to access visual information. This anticipatory optimization is particularly pronounced when sensory evidence is weak. We formalize this behavior with a simple generative model in which eye movements are selected to anticorrelate the visual input, thereby increasing the information available for encoding, while balancing this gain against the cost of moving the eyes. Remarkably, this minimal principle quantitatively captures gaze behavior across conditions and individuals, revealing how task demands, current visual input and movement costs jointly shape gaze. Together, these findings suggest that eye movements are not merely a consequence of where observers choose to look, but a means of actively shaping the sensory signals through which visual information is encoded. Anticipatory control of self-generated motion may thus provide a general principle of active visual information sampling.

## Results

Our study design builds on the theoretical prediction that optimal encoding of spatial structure depends on the amplitude of self-generated retinal motion: larger eye movements should favor the encoding of low SFs, whereas smaller movements should favor high SFs, as proposed by two related recent accounts [23, 28]. The intuition underlying these predictions is illustrated in Fig. 1B-C.

To test whether observers spontaneously exploit this relationship when controlling their gaze, we designed a paradigm that dissociates the SF relevant to the task from the SF content of the immediate visual input. Under natural viewing conditions, task demands, stimulus properties and the need to foveate relevant objects are closely intertwined, making it difficult to determine whether gaze reflects what observers are looking for or simply what is currently visible. We therefore present gratings across the entire visual field, such that eye movements are neither necessary to foveate the target nor required to perform the task (Fig. 2A). In separate sessions, observers detected either a full-field low SF (LSF; 0.1 cpd) or a high SF grating (HSF; 10 cpd) embedded in bandpass noise (1 cpd), with target contrasts varied across trials. Crucially, the visual input was identical across the two tasks, allowing us to dissociate changes in gaze driven by the information observers were seeking, from gaze changes driven by the SF content of the current stimulus at display.

**Figure 2:**
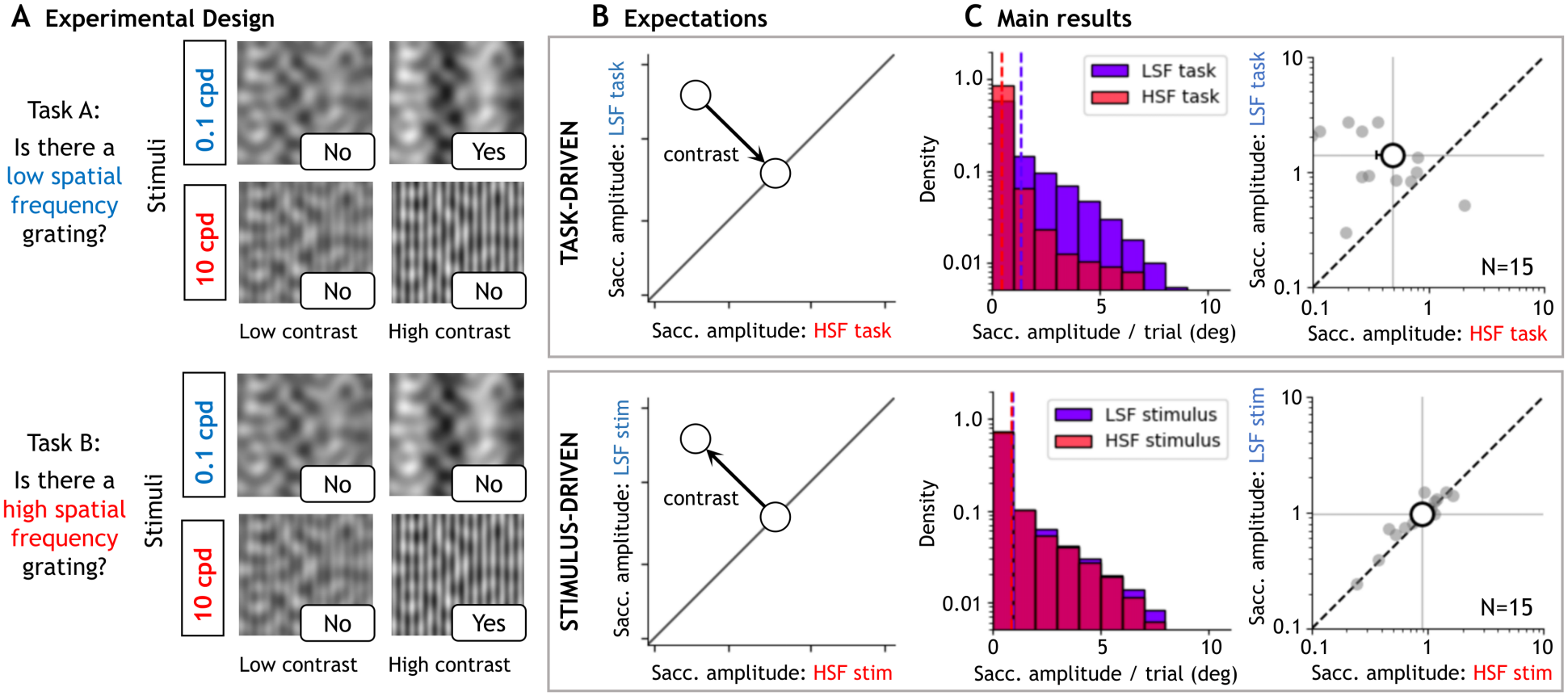
Gaze patterns are tuned to task, but not stimulus. (A) In separate sessions, observers detected either a low SF (0.1 cpd) or a high SF (10 cpd) grating in bandpass noise (1 cpd). The same stimuli were presented in both tasks. Grating contrast varied across trials. Because gratings covered the entire display, eye movements were not required to do the task. (B) This task design allowed us to separate saccade amplitudes according to whether the observers’ task was to detect a low or high SF target (top), irrespective of the stimulus, or according to the actual stimulus on a given trial, irrespective of task (bottom). A task-dependent gaze strategy predicts larger (higher amplitude) and more frequent saccades when searching for low SFs, whereas a stimulus-driven strategy predicts larger saccades whenever a low SF grating is present, particularly at high contrast. (C) Observers made larger and more frequent saccades when searching for low SFs (top panel), whereas saccade amplitudes were largely unaffected by the SF of the visible stimulus (bottom panel). Left panels show histograms of trial-wise mean saccade amplitudes (including zero for trials without saccades). Right panels show observer means; white circles indicate the group mean ± s.e.m.

This design yielded two opposing predictions for gaze control. If observers anticipate and exploit the sensory consequences of their eye movements, they should adjust the magnitude of self-generated retinal motion according to the SF they are *seeking*: larger and more frequent saccades should favor LSF information, whereas smaller and less frequent saccades should favor HSF information (Fig. 2B, top row). Moreover, because the benefit of such sensory enhancement should be greatest when the available evidence is weak, this task-dependent modulation should be strongest at low target contrasts. Conversely, if gaze is primarily stimulus-driven, saccade amplitudes should depend on the SF currently present in the visual input, irrespective of the observer’s task (Fig. 2B, bottom row). Such stimulus-driven modulation should be most apparent when the target is highly visible, and therefore strongest at high grating contrasts.

### Gaze is strongly tuned to task demands, but only weakly to stimulus content

Observers consistently made larger and more frequent saccades when searching for the LSF grating than when searching for the HSF grating (paired t-test: *t*(14) = −3.22, *p* = 0.006, Cohen’s *d* = 1.36, 95%-CI = [−1.52, −0.30]; BF_10_ = 8.25). This difference was in the direction predicted by anticipatory optimal encoding (Fig. 2C, top row), and strikingly consistent across observers. All but one observer showed the predicted effect, although its magnitude varied between individuals. The effect was apparent in virtually every trial, and was preserved in the aggregated observer-level measurements. Thus, the group effect was not driven by a small subset of observers or a handful of atypical trials. Importantly, this systematic tuning emerged even though eye movements did not provide any location-advantage nor did observers receive any incentive, be it performance-based reward nor trial-by-trial feedback. Observers spontaneously and intuitively adjusted their eye movements according to the SF they were searching for, even in the absence of an explicit incentive or instruction to do so.

In contrast, the SF of the currently visible stimulus exerted a much weaker influence on gaze. Because the same physical stimuli were presented in both tasks, we could analyze the same trials but group them according to the SF of the grating that was actually present on the display. Across observers, saccade amplitudes showed little systematic dependence on the SF of the visible grating (paired t-test: *t*(14) = −1.60, *p* = 0.132, Cohen’s *d* = 0.19, 95%-CI = [−0.17, 0.03]), although some individuals exhibited measurable stimulus-driven effects (Fig. 2C, bottom row). Bayesian analysis provided weak evidence for the absence of a stimulus-dependent effect (BF_01_ = 1.34). Even at high contrasts, when the SF content of the grating was most readily visible, this stimulus effect remained small compared with the task-dependent modulation and even slightly reverses (Fig. S1). Thus, the stark change in gaze behavior was primarily determined by the information observers were searching for, rather than by the SF content of the current visual input (individual data in Fig. S3A).

### Observers flexibly adjust their gaze strategy to the sensory evidence

The strong task dependence of saccade amplitude raises the question of whether observers adopt a fixed gaze strategy for each task, or instead adjust their eye movements within trials according to the expected sensory benefit. If eye movements are used to compensate for limited sensory evidence, their deployment should depend on grating visibility. Consistent with this prediction, observers made fewer saccades when the target was more visible in both tasks (linear mixed-effect regression; LSF: *z* = −2.87, *p* = 0.004; HSF: *z* = −3.87, *p* < 0.001, Fig. 3A). While we observed a qualitatively similar reduction in saccade amplitude (Fig. 3B), this was not significant in either task (LSF: *z* = −0.80, *p* = 0.427; HSF: *z* = −1.51, *p* = 0.131). Note, however, that because the number of saccades decreased substantially with increasing contrast, estimates of saccade amplitude at high contrasts may be less reliable due to the increasingly small number of remaining saccades. Thus, the limited number of observations at high contrasts may have contributed to the nonsignificant amplitude effects. Nevertheless, these patterns suggest that observers did not simply adopt a fixed session-wise saccade strategy. Rather, they moved their eyes more often when sensory evidence was weak, and moved their eyes less often when the available evidence was already strong.

**Figure 3:**
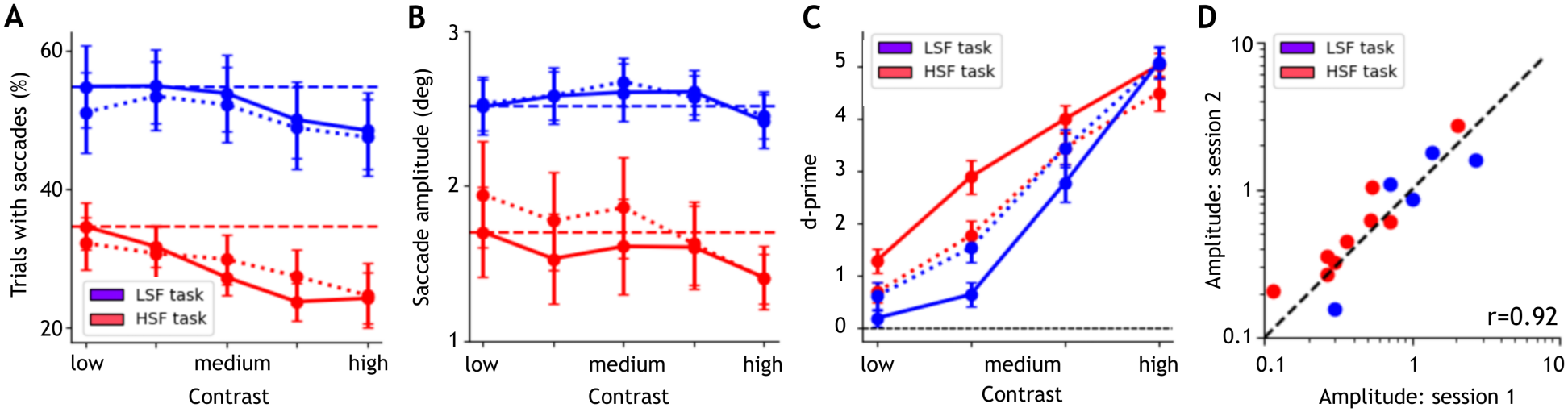
**Gaze strategies scale with sensory evidence but remain robust to task difficulty.**(A) Proportion of trials with a saccade as a function of grating contrast. Solid lines show original sessions and dotted lines performance-matched sessions (also used in B and C). Dashed horizontal lines show the proportion for low contrasts in the original sessions, to facilitate comparison of trends across contrast levels. Exact contrast values are omitted because they differed across observers in the performance-matched sessions. Observers made fewer saccades if the target was more visible. (B) Mean saccade amplitude, excluding trials without saccades. Saccades were empirically smaller on average when targets were more visible (particularly in the HSF task), though this effect was not significant. (C) Perceptual sensitivity (*d*^′^) across sessions. Matching performance substantially reduced the difference in task difficulty between tasks. (D) Test-retest reliability of mean saccade amplitude across original and repeated sessions (*r* = 0.92). Data represent mean ± s.e.m. across observers.

This dependence on visibility is consistent with a cost-benefit account of gaze control. When a target is difficult to detect, the temporal modulation caused by self-generated retinal motion has a net benefit. Conversely, if targets are intrinsically higher contrast, the benefit of temporal modulation is outweighed by the cost of eye movements. Notably, this pattern contrasts with the predictions of a purely bottom-up account, under which higher grating contrast would be expected to exert a stronger influence on gaze behavior.

Although increased grating visibility consistently reduced eye movements across observers, this within-task reduction was substantially smaller than the pronounced difference in gaze behavior between the two tasks (Fig. 3A–B). Together, these findings suggest that gaze behavior is primarily driven by the information observers seek, while also revealing a more subtle but systematic flexibility in how observers deploy their gaze strategies in response to the available sensory evidence.

### Gaze strategies are robust to differences in task difficulty

The previous results show that observers flexibly scale their eye movements according to the available sensory evidence. This raises a related question: could the difference between LSF and HSF gaze strategies itself merely reflect a difference in task difficulty? Although we designed the two tasks to produce comparable perceptual performance, many observers performed better in the HSF task at identical physical contrasts (Fig. 3C, continuous lines). We therefore conducted a third session with the same observers to test whether the gaze strategies remained when the two tasks were matched for performance. For each observer, we fitted psychometric functions separately for the LSF and HSF tasks. We then repeated the task (either LSF or HSF) in which performance was closer to ceiling or floor, using contrasts selected from the psychometric fits to match its performance to that of the other task (Fig. 3C, dotted lines). This procedure allowed us to reduce differences in task difficulty while keeping the task itself unchanged.

Matching perceptual performance had little effect on the characteristic gaze strategies (Fig. 3A-B). Observers again made larger and more frequent saccades when searching for LSF information than when searching for HSF information, and the previously observed task- and stimulus-dependent effects were reproduced. Mean saccade amplitudes were highly reliable across repeated measurements, with a test-retest reliability of *r* = 0.92 (Fig. 3D). Thus, although sensory difficulty modulates the deployment of eye movements, differences in difficulty do not account for the robust task-dependent gaze strategies observed here.

Importantly, this control also reveals how consistently observers maintain their task-dependent gaze strategies, both within and across experimental sessions. Even when perceptual performance was experimentally brought closer between tasks, observers continued to exhibit the characteristic difference between LSF and HSF search, and these strategy differences remained consistent over days to weeks. Together with the contrast-dependent modulation observed above, this suggests that sensory evidence primarily scales the deployment of a gaze strategy, whereas the information sought by the task determines which strategy observers adopt. The persistence of these task-dependent strategies across extended time intervals further suggests that they reflect stable behavioral tendencies rather than transient adaptations to a particular session or stimulus set.

### The sensory consequences of gaze dynamically interact with stimulus properties

Our primary aim was to characterize how observers spontaneously control gaze in the absence of explicit instructions about whether or how to move their eyes. The strong and systematic dependence of gaze on the SF relevant to the task is consistent with observers adapting their eye movements to the sensory information required for the task. We next asked whether variations in these spontaneous eye movements also affected perceptual performance. Although our paradigm was not designed to establish a causal effect of saccades on performance, it can provide insight into the sensory consequences of observers’ spontaneous gaze behaviors.

We focused this analysis on the LSF task, in which observers made a sufficient number of both small and large eye movements. In the HSF task, by contrast, observers adhered much more closely to the optimal strategy, resulting in virtually no trials with large eye movements, and therefore limited variation in saccade amplitude to examine their relationship to performance.

In our main analyses, we considered the 250-ms interval during which the target was presented at maximum contrast. Because the target was always ramped up to this contrast before this interval, we could also examine the preceding period in which sensory evidence was still increasing. At maximum contrast, larger saccades were consistently associated with reduced sensitivity in the LSF task (logistic regression: *β* = −0.168, *z* = −4.84, *p* < 0.001; Fig. S2A). Thus, rather than being associated with enhanced performance, larger saccades coincided with reduced performance when the stimulus had reached maximum contrast, potentially reflecting saccadic suppression [29]. In the preceding ramping-in interval, the relationship was less consistent across observers. Although some observers showed improved performance with larger saccades, others did not (*β* = −0.067, *z* = −1.57, *p* = 0.116), indicating that the relationship between gaze behavior and performance depends on the exact spatiotemporal dynamics of the sensory signal.

We further asked whether the relative orientation between saccades and the grating influenced performance. Grating orientation was randomized to one of four orientations across trials and was not known to observers in advance. The vast majority of saccades were horizontal and were largely unaffected by grating orientation. While the point estimate of performance showed an increase with relative orientation, such that detection was better when saccades were oriented orthogonally rather than parallel to the grating, this effect did not reach statistical significance (logistic regression: *β* = 0.0016, *z* = 1.65, *p* = 0.099; Fig. S2B).

These results provide a complementary perspective on the spontaneous gaze strategies described above. Observers systematically adjusted their eye movements according to the task-relevant SF, adopting a strategy consistent with theoretically optimal visual sampling. Notably, this strategy was maintained even though it did not translate into a measurable improvement in perceptual performance here—though recall that because orientations and contrasts were interleaved, observers could not predict the difficulty of an upcoming stimulus. This is particularly striking given that similar gaze strategies have previously been shown to enhance visual sensitivity for the SF tested here [24, 27]. The persistence of gaze adjustments even in the absence of a measurable performance benefit suggests that the SF dependence of gaze behavior reflects a strong intrinsic bias in visual sampling. We return to this distinction below, considering how fundamental properties of visual processing may shape gaze behavior independently of their immediate perceptual benefits.

### Computations underlying the control of gaze

The systematic dependence of saccade amplitude on the task-relevant SF suggests that the mechanisms underlying gaze behavior are not merely reactive, but anticipate the sensory consequences of eye movements. We propose that a fundamental function of eye movements is to generate *anticorrelated* visual signals over time: by shifting the visual signal across the retina, eye movements produce successive visual samples with opposing luminance patterns, maximizing temporal contrast (Fig. 4A-B). This idea builds on the broader proposal that eye movements reduce temporal redundancy in the visual input [23, 28], but offers a more specific and mechanistically explicit account of how this may be achieved.

**Figure 4:**
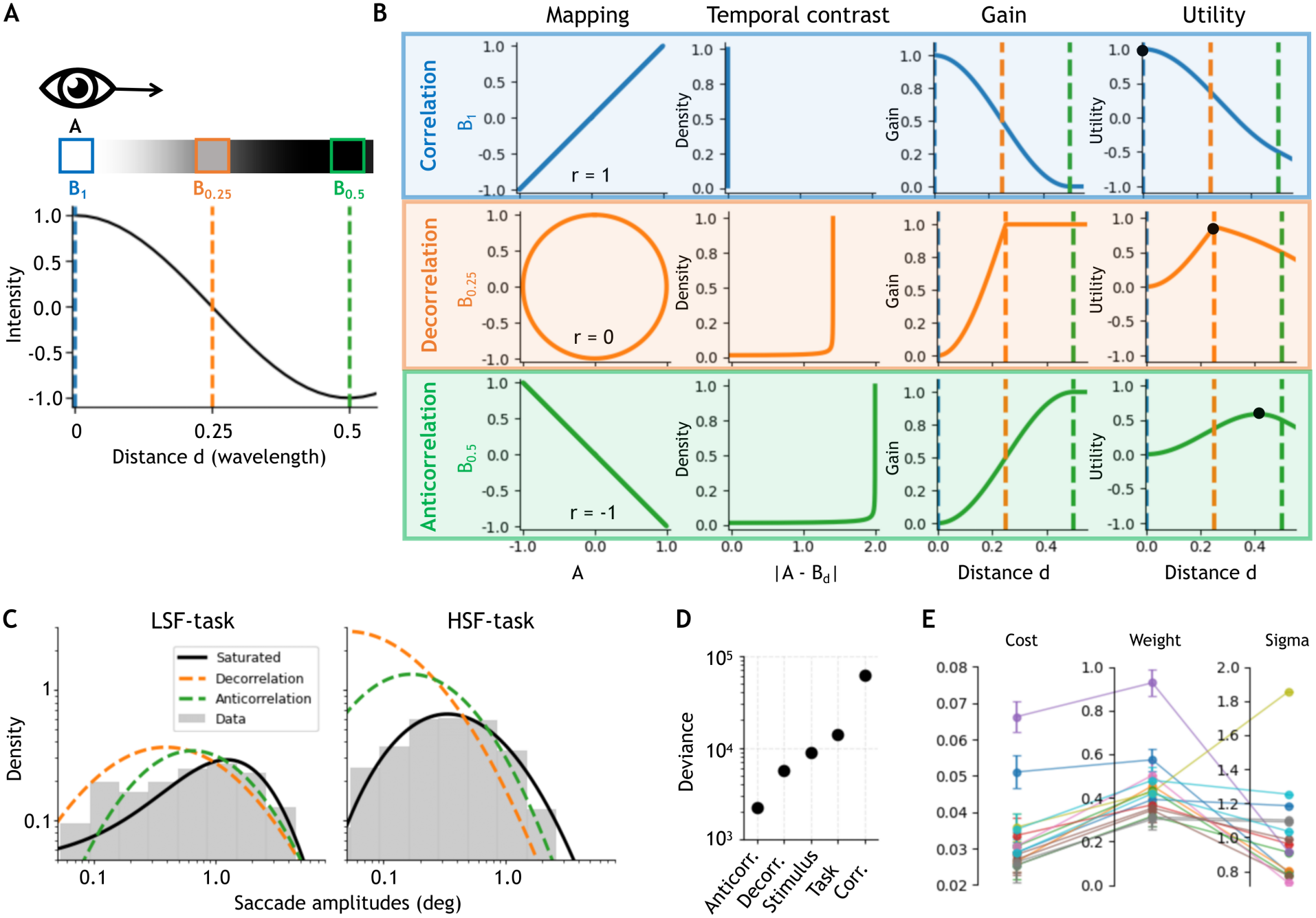
Normative model of possible functions of eye movements. (A) Saccade amplitude relative to the wavelength of a sinusoidal grating determines the relationship between visual samples before (*A*) and after (*B_d_*) the movement. Displacements of one, quarter, and half a wavelength yield perfect correlation, zero correlation, and perfect anticorrelation between the intensities before and after a gaze shift. (B) Illustration of the three candidate objectives. *Mapping*: Relationship between pre- and post-saccadic stimulus intensities for each displacement. *Temporal contrast*: Absolute difference between pre- and post-saccadic intensities is maximal for half-wavelength displacements. *Gain*: Model-defined sensory gain for each objective, which peaks at its corresponding displacement. *Utility*: Optimal saccade amplitude (black dots) emerges from the balance between sensory gain and movement cost. Illustrated gain represents the component associated with each objective; total gain also includes task- and stimulus-dependent contributions (Eq. 6). (C) Empirical saccade-amplitude distributions (histograms) and model predictions (curves). The anticorrelation model provides the best account. The correlation model is not shown because it so poorly fits. The saturated model shows the best-fitting log-normal distribution for each condition, which provides a benchmark for model performance. (D) Model goodness-of-fit, quantified as in-sample deviance. The anticorrelation model outperforms the correlation and decorrelation models. Two restricted anticorrelation models, in which optimal saccade amplitude depends exclusively on task-relevant or stimulus SF, are also shown. (E) Fitted anticorrelation-model parameters across 10 independent model fits per observer. Parameters describe movement cost, the relative weighting of task- and stimulus-dependent gain, and variability around the optimal saccade amplitude.

To test this proposal, we developed a generative model of saccade amplitude and compared three candidate objectives: eye movements aim to preserve (correlate), eliminate (decorrelate), or reverse (anticorrelate) the relationship between successive visual samples. For a sinusoidal grating, the relationship between successive samples depends on the retinal displacement relative to the wavelength of the grating (Fig. 4A-B). Zero-wavelength displacements return the same signal and produce perfect correlation, quarter-wavelength displacements produce zero correlation, and half-wavelength displacements produce perfect anticorrelation. Each objective predicts a different preferred saccade amplitude (Fig. 4B, *Gain*). While decorrelation is closely related to the idea that eye movements reduce redundancy in the visual input, anticorrelation implies a more specific principle: eye movements are selected to maximize the temporal differences between successive visual samples. The correlation model, in contrast, provides a useful baseline, describing gaze behavior without an additional incentive to temporally modulate successive visual samples.

Here, we deliberately kept the model minimal to isolate the core computational principles underlying gaze control. For each candidate objective, we defined a sensory gain function, *G*, which describes the gain associated with a saccade amplitude *a*, given the task-relevant SF *f_task_* or the dominant SF of the current stimulus *f_stim_* (Eq. 3-5)^1^. The total gain was a weighted sum of these two contributions (Eq. 6). We then balanced this gain against a simple quadratic movement cost:

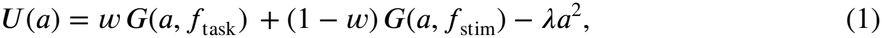

Here, *w* determines the relative contribution of the task- and stimulus-dependent gains, while *λ* scales the movement cost. The predicted optimal saccade amplitude, *a*^∗^, was the amplitude that maximizes the utility *U*(*a*). To account for variability in gaze behavior, we modeled observed saccade amplitudes as a log-normal distribution centered on *a*^∗^ [30], with *σ* determining the spread around this optimum. The model therefore has three interpretable free parameters: the relative weighting of task and stimulus influences *w*, the cost of movement *λ*, and the variability of saccade amplitudes *σ*. Model parameters were estimated across conditions simultaneously, either jointly across observers or separately for each observer, rather than independently for each experimental condition. This allowed us to test whether a single set of computational principles could account for the systematic changes in gaze behavior across task demands and stimulus visibility.

Despite its simplicity, the model captured the principle structure of the observed gaze behavior (Fig. 4C). The anticorrelation model provided the best account of the empirical saccade-amplitude distributions, outperforming both the correlation and decorrelation models (Fig. 4D). Its predictions reproduced the systematic dependence of saccade amplitude on task-relevant SF without requiring condition-specific parameters. Notably, the fitted weights were generally close to 0.5, indicating that both task-relevant and stimulus-dependent information contributed substantially to the predicted gain (Fig. 4E). Thus, gaze behavior was not determined exclusively by either the observer’s current goal or the properties of the visual input, but reflected a combination of both (individual data in Fig. S3B-C).

## Discussion

Eye movements play a fundamental role in visual processing, as they determine what information is available to the visual system. Much research has therefore focused on understanding where observers look, examining how task goals [10, 11, 31], stimulus saliency [8, 9, 32, 33], and selection history determine gaze behavior [12–15, 34, 35]. Implicit in much of this work is the idea that eye movements primarily serve to select relevant visual information, effectively determining which parts of a scene are brought into the fovea, the central region of the retina with the highest visual resolution and the least susceptibility to visual clutter [36, 37].

However, eye movements do more than simply change where we look. By moving the eyes across the visual scene, they transform spatial patterns into spatiotemporal signals on the retina, with the resulting temporal modulations depending on both the spatial structure of the stimulus and the characteristics of the movement [17, 38, 39]. The importance of these self-generated temporal modulations for visual processing has been proposed for decades [40, 41], and has received renewed attention in recent years, as empirical evidence for their contribution to spatial encoding has accumulated [24, 42–44]. This has led to the proposal that eye movements may serve not only to select relevant visual information, but also to optimize its encoding by shaping the spatiotemporal signals available to the visual system [23, 28]. Yet, whether observers spontaneously exploit these encoding benefits according to the information they seek remains largely unknown.

Here, we show that observers spontaneously adjust their eye movements according to their perceptual goals, even when these movements are neither required to perform the task nor explicitly instructed or incentivized. Specifically, observers made systematically larger and more frequent saccades when detecting low rather than high SF information, in line with previous work that interpreted this effect as stimulus-driven [25–27]. This task-dependent modulation was pronounced across observers and experimental conditions, and was substantially stronger than gaze modulations in response to changes in the currently presented stimulus. These findings suggest that observers are sensitive to the sensory consequences of their eye movements, and adjust their gaze according to the spatial information they are seeking in line with the predictions of an optimal encoding account. In other words, gaze behavior appears to reflect not only the selection of task-relevant locations, but also the anticipated consequences of sampling visual information with different eye movement amplitudes and velocities.

To investigate the computational principles underlying this gaze control, we developed a generative model and compared alternative objectives that might govern the temporal relationship between successive visual samples. Our approach builds on recent proposals that one core function of saccades is to reduce temporal redundancy in the visual input [23, 28]. Early implementations of this idea proposed that saccades preferentially enhance low spatial and high temporal frequencies by inducing transient overshoots in retinal ganglion cells [45], or suggested that the perceptual consequences of a saccade can be approximated by an abrupt stimulus offset followed by the onset of a spatially displaced pattern [27]. These accounts highlight how saccades transform the temporal structure of the visual input, but leave open the specific computational principle that might govern these transformations. To address this, we implemented two candidate objectives in which saccades either decorrelate or anticorrelate successive visual samples, and compared their predictions with a correlation objective that provided no incentive for eye movements. Our results suggest that saccades actively drive visual samples towards anticorrelation, effectively maximizing temporal contrast (Fig. 4). This provides a clear computational hypothesis for the role of eye movements in visual encoding. It also strengthens the link between active visual sampling and principles of efficient coding, which propose that sensory systems adapt their representations to reduce redundancy in the input and maximize the information conveyed by limited neural resources [46, 47]. Our findings suggest that redundancy reduction may not only be achieved through neural mechanisms, but also through active anticipatory visual sampling: depending on the agent’s goals, saccades may contribute to a visual input with maximal temporal contrast, and potentially information, between successive samples.

In addition, our model provides a framework for understanding how task demands, stimulus properties, and movement costs jointly shape gaze behavior. This relates to the broader view of vision as sequential decision-making, in which observers actively select eye movements based on their current goals and sensory information [48, 49]. Previous work has characterized these decisions in terms of selecting salient locations [8], information maximization [50], or task-specific performance optimization [51, 52]. More recently, computational approaches have framed gaze selection as sequential decision-making under uncertainty, in which observers balance the expected information gained from an eye movement against its associated costs [53, 54]. This framework has been particularly useful for understanding where observers direct their gaze, for example during visual search. Here, we apply a similar logic to a different aspect of active vision: how observers exploit the visual transients generated by their own eye movements. Our model combines task-dependent and stimulus-dependent sensory gain with a cost associated with eye movements, allowing us to examine how these factors contribute to gaze selection.

A notable finding of our modelling is that, for most observers, task- and stimulus-driven gain contributed almost equally to predicted gaze behavior (Fig. 4E). This suggests that observers may balance their perceptual goals with the statistical properties of the visual input when selecting their eye movements. However, this interpretation should be considered alongside another feature of the model predictions: all model variants predicted more small-amplitude saccades than were observed empirically (Fig. 4C). This discrepancy may partly reflect limitations in detecting very small gaze shifts below 0.5 degrees, even with state-of-the-art eye trackers. We did not account for this measurement limitation in our model, which may also affect the estimated contributions of task- and stimulus-driven gain. In particular, the model may overestimate the stimulus-driven contribution to compensate for the underrepresentation of small saccades in the empirical data. This may be especially relevant for the HSF task, where task-dependent gain alone predicts an optimal saccade amplitude of only 0.05 degrees. Due to the background noise of 1 cpd, the stimulus-driven contribution shifts this optimum towards 0.5 degrees, slightly favoring smaller saccades in the LSF task and larger saccades in the HSF task. Although this raises the possibility that the model overestimates the influence of stimulus statistics, it also generates a testable prediction: stimulus-dependent information may be particularly important when task demands favor very small eye movements. Future experiments with even more precise eye tracking and independent manipulations of target and background SFs could test this prediction and help clarify how task demands and stimulus statistics jointly shape gaze behavior.

Our framework also raises questions about how gaze strategies depend on observers’ expected perceptual gain and the effort associated with eye movements. Previous work has shown that movement costs and task incentives influence where and when observers move their eyes [54–56]. For example, in our experiment, observers did not know the contrast or orientation of the upcoming target. Knowing these properties in advance, for instance in a blocked design, could change the expected benefit of an eye movement. If observers knew that targets would always have high contrast, the additional sensory gain provided by a saccade might be less beneficial, potentially reducing eye movements further and diminishing the task-dependent differences observed at high contrasts (Fig. 3A-B). Similarly, knowing that targets would always be horizontal gratings might influence saccade direction and, in turn, visual encoding [57]. We therefore argue that eye movements should be considered inseparable from the visual input: they shape the sensory signals available for perception, while their selection depends on task demands, expectations, and movement costs. Consequently, differences in perception across tasks or experimental conditions may be mediated, at least in part, by changes in eye movement behavior. To fully understand visual perception, it is therefore unavoidable to consider not only the stimuli presented to observers, but also how observers actively sample them.

An important question raised by our findings is why the pronounced task-dependent differences in saccade amplitude did not produce comparably clear improvements in detection performance. Previous studies have shown that saccades can improve visual sensitivity under comparable conditions. For example, Deubel and Elsner [27] found enhanced detection of stationary low SF patterns following involuntary saccades, and more recent work has shown that large saccades selectively improve post-saccadic visibility of low SFs [24]. However, eye movements can also transiently reduce visual sensitivity through saccadic suppression [29]. These effects are not necessarily contradictory: whether a saccade facilitates or impairs detection may depend on when visual information is sampled relative to the movement. Thus, the precise temporal relationship between stimulus presentation and eye movements may be critical in determining their perceptual consequences [39].

A strength of our study is that we could measure spontaneous gaze behavior across task conditions, revealing how observers adapt their eye movements to changing demands. However, several aspects of our design may have limited our ability to detect corresponding improvements in performance. Our stimuli were presented for less than a second, including their gradual ramp-up, whereas previous studies demonstrating improved sensitivity following large saccades used substantially longer presentations, in some cases lasting several seconds [24, 27]. Our presentation durations may therefore have been too short for these benefits to emerge. Moreover, observers received neither performance feedback nor incentives to maximize detection. Nevertheless, the pronounced task-dependent adjustments in gaze behavior, despite yielding no measurable performance benefits, highlight a strong bias in visual sampling according to SF. We therefore see our findings not as evidence against a role for eye movements in visual encoding, but as motivation to investigate when these spontaneous sampling strategies translate into perceptual benefits. Future work could extend stimulus durations, systematically manipulate stimulus timing relative to saccades, and examine how gaze strategies change when observers are explicitly encouraged to optimize performance.

Together, our findings suggest that eye movements shape not only where observers look, but also how spatial information is encoded over time. By systematically adjusting saccade amplitude according to task-relevant SF, observers spontaneously transform the visual input in a manner consistent with optimal anticipatory gaze control. The proposed anticorrelation objective provides a specific computational hypothesis for how eye movements shape successive visual samples, while the gain-cost framework offers a broader account of how gaze strategies emerge from the interaction between task demands, stimulus properties, and movement costs. These findings have broader implications for how we understand visual processing. In neuroscience, eye movements are increasingly recognized as a major driver of neural activity [58–61], and the changes they induce in the spatiotemporal structure of the retinal input may help explain how they shape ongoing sensory responses [62]. More generally, if eye movements influence the visual information available for perception, and their characteristics depend on task demands and expectations, then changes in gaze behavior may contribute to differences in perceptual processing across tasks and conditions. Eye movements should therefore be measured and considered when interpreting perceptual and neural responses, rather than treated simply as a separate aspect of vision and cognition. Understanding visual perception thus requires studying not only the stimuli observers view, but also how they actively sample them.

## Materials and Methods

### Experimental design

#### Subjects

We collected data from 15 observers (7 female, 8 male; age range: 20-40 years), all of whom had normal or corrected-to-normal vision. All observers completed three experimental sessions and were naive towards the purpose of the study, with the exception of one author. Participation was voluntary, and no financial compensation was provided. The study protocol was approved by the institutional ethics committee of the TU Darmstadt (approval EK 17/2026), written informed consent was obtained from all observers prior to participation, and all procedures adhered to the Standard 8 of the American Psychological Association’s “Ethical Principles of Psychologists and Code of Conduct” (2017).

Three additional observers not counted in the 15 were excluded from the study. Two observers were excluded due to unsuccessful eye tracking calibration caused by central light reflections on their glasses, and one was excluded because they were not able to perform the task during the practice phase.

#### Apparatus

The experiment was conducted in a darkened room. Stimuli were projected onto a 56 x 100 cm projection screen using a PROPixx DLP Projector (Vpixx Technologies, Saint-Bruno, QC, Canada) positioned 95 cm behind the screen. The projector was operated in its default video mode (8 bits per colour channel; 24 bits per pixel), and provided a spatial resolution of 1,080 x 1,920 pixels at a refresh rate of 120 Hz (frame duration: 8.3 ms). Observers viewed the screen binocularly from a distance of 145 cm, with their head position stabilized on a chin rest. At this viewing distance, the screen resolution corresponded to 49 pixels per degree of visual angle.

Eye movements from both eyes were recorded with a desk-mounted infrared eye tracker (TRACKPixx3) at a sampling rate of 2 kHz. All hardware components were interfaced via a DATAPixx3 (Vpixx Technologies). Stimulus presentation was controlled by a Linux machine running Ubuntu 22.04 LTS. Experimental code was implemented in Python 3.10. Stimuli were generated using stimupy [63] and presented with PsychoPy [64] in conjunction with pypixxlib. Observer responses were collected via a standard QWERTY keyboard.

#### Stimuli

All stimuli consisted of a single sinusoidal grating, which was either low spatial frequency (LSF, 0.1 cpd) or high spatial frequency (HSF, 10 cpd), superimposed on a two-dimensional noise pattern. Mean and background luminance were held constant at 100 cd/m2.

The Michelson contrasts of the gratings were varied across trials. In the main sessions, physical contrast levels were fixed at 0 (catch trials), 0.010, 0.019, 0.035, and 0.065, based on prior piloting. In the third, performance-matched session, contrast levels were adjusted for each observer such that performance in the repeated condition (LSF or HSF) matched performance in the non-repeated condition. In other words, if we repeated the LSF task with an observer, we selected five contrast levels that would lead to the same performance as the observer has achieved in the HSF task, and vice versa. To find these performance-matched contrast levels, we fitted psychometric functions. Gratings were presented at one of four random orientations (0^◦^, 45^◦^, 90^◦^, and 135^◦^) and with one of five random phase offsets on each trial, to ensure that any systematic differences in gaze behavior could not be attributed to a specific orientation or phase.

The noise masks consisted of isotropic narrowband noise with a center SF of 1 cpd and a frequency bandwidth of one octave. Noise contrast (root-mean-square contrast; standard deviation divided by mean luminance) was fixed at 0.1 across all trials and all three sessions. The addition of noise reduced overall stimulus visibility, which enabled the use of a broader and more naturalistic range of grating contrasts [65].

Stimuli subtended 20 x 30 degrees of visual angle. To avoid border artifacts, we applied a raised cosine window to the outermost 10% of the stimuli. Spatial and temporal stimulus parameters were jointly selected such that the LSF and HSF gratings were symmetrical around the noise center frequency in log10-space and, according to the spatiotemporal contrast sensitivity function [16], would yield comparable sensitivity.

#### Procedure

All observers completed three experimental sessions on three different days, each following an identical procedure. The main difference between sessions was the target SF observers were instructed to detect. In the first two sessions, observers searched for either a LSF or HSF grating in randomized order. In the third session, one of the two conditions was repeated, with the target presented at a difficulty matched to that of the non-repeated task.

At the beginning of each session, observers were introduced to the detection task by being shown an example target grating (LSF or HSF). They were instructed to indicate, via button press, whether a grating of the target type was present in the noise stimulus, irrespective of its orientation. Observers then practiced the task at high grating contrast, receiving trial-wise feedback, until they achieved a detection rate of at least 90% and reported feeling comfortable with the procedure. Following practice, the eye tracker was calibrated and data collection was initiated.

Each experimental session comprised 720 trials. Both grating types (LSF and HSF) were presented in every session, irrespective of the target observers were instructed to detect. Each grating type was presented at four contrast levels, with 80 trials per contrast level. These trials comprised four orientations, five phase shifts and four repetitions (4 × 5 × 4 = 80), yielding 640 experimental trials in total (2 × 4 × 80). An additional 80 catch trials, in which targets were presented at zero contrast, were included to estimate false-alarm rates and characterize eye movement strategies in the absence of a target. Observers were offered a break after every 72 trials.

Each trial was initiated once observers maintained fixation within the central 10^◦^ diameter for 250 ms. Although this fixation requirement was not explicitly communicated to observers, they naturally maintained fixation within this region. The stimulus was then presented using a gradual contrast modulation consisting of a 500 ms fade-in, a 250 ms period at full contrast, and a 500 ms fade-out. Observers could respond at any time following stimulus presentation, with no response deadline. The next trial began following an intertrial interval of 250ms.

Drift checks were performed at the beginning of each experimental block to ensure accurate eye tracking throughout the session. At the end of each session, observers completed a brief debriefing in which they were asked whether they had noticed anything unusual during the experiment and whether they had developed or adopted any particular strategy to perform the task.

### Statistical analyses

All statistical analyses were performed in Python using the Pingouin [66] and Statsmodels [67] packages. To assess task- and stimulus-dependent differences in gaze behavior, we performed paired-sample t-tests. For each observer, mean saccade amplitudes were calculated separately for each condition, and the resulting observer-level means were used as input for the statistical analyses. In addition, we calculated Bayes factors (BF_10_) to quantify the relative evidence for the alternative versus null hypothesis. Bayes factors were calculated using the default JZS Bayesian t-test with a Cauchy prior (scale parameter *r* = 0.707). All tests were two-sided.

To assess the effect of target contrast on saccade rate and amplitude, we fitted linear mixed-effects models separately for each task. For each observer and contrast level, we calculated the mean saccade amplitude and the proportion of trials containing a saccade (saccade rate). Target contrast was included as a continuous fixed effect, while observer identity was included as a grouping factor with correlated random intercepts and slopes for contrast. This allowed both baseline gaze behavior and its dependence on target contrast to vary across observers.

#### Performance analysis

We examined the relationship between spontaneous eye movements and perceptual performance in the LSF condition, in which the larger range of saccade amplitudes provided sufficient trial-to-trial variation for this analysis. The HSF condition was not included because the strong adherence to the predicted gaze strategy resulted in few trials with large saccades.

Performance was analyzed on a trial-by-trial basis using logistic regression (logit analysis) with response (correct or incorrect) as the dependent variable. To examine whether the relationship between saccades and performance depended on the temporal evolution of the stimulus, analyses were performed separately for the 250-ms interval during which the stimulus was presented at maximum contrast and for the preceding 500-ms interval during which stimulus contrast was ramped up. The mean saccade amplitude (logarithm to base 10) was included as a continuous predictor in each model.

We next assessed whether performance varied as a function of the orientation of saccades relative to the stimulus in both the LSF and HSF tasks. Grating orientation was randomized independently across trials and was therefore not predictable when a saccade was initiated. Relative orientation was defined as the absolute angular difference between saccade direction and grating orientation, constrained to the range [0^◦^, 90^◦^], with 0^◦^ corresponding to parallel and 90^◦^ to orthogonal orientations. Performance was modeled as a function of relative orientation using logistic regression.

To assess the contribution of relative orientation while accounting for stimulus strength, we additionally fitted a logistic regression model including log-transformed stimulus contrast as a covariate. Regression coefficients were estimated using maximum likelihood. Statistical significance of individual coefficients was assessed using Wald *z*-tests.

#### Data availability

The study was preregistered prior to data collection including hypotheses, sample size, and analysis plan (https://osf.io/mxev3). The preregistration, behavioral data, and all scripts to generate the results and figures will be made publicly available upon paper submission.

### Computational modeling

To formalize the hypothesis that eye movements increase task-relevant temporal modulations of the visual input, we developed a generative model in which saccade amplitude is determined by the balance between sensory gain and movement cost. The model operates on the SF of the visual signal and predicts a probability distribution over saccade amplitudes for each stimulus condition.

#### Sensory gain

For a sinusoidal grating with SF *f*, the correlation between two samples separated by a retinal displacement *a* is

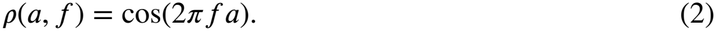

This relation follows directly from the periodic structure of the grating. A displacement of either zero or one wavelength 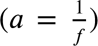 therefore produces perfect correlation, a displacement of half a wavelength 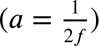 produces perfect anticorrelation, and a displacement of one quarter wavelength 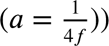 produces zero correlation.

We considered three definitions of sensory gain (Fig. 4). The correlation gain is defined as

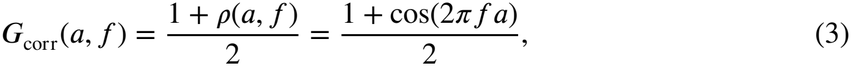

such that maximum correlation and gain coincide. The anticorrelation gain is defined as

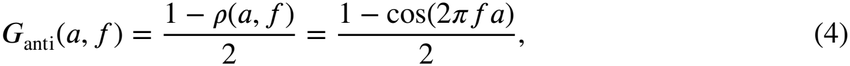

such that gain increases as samples become anticorrelated. In contrast, the decorrelation gain is defined as

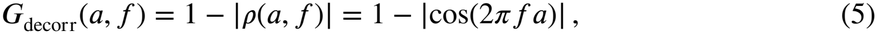

such that zero correlation leads to maximal gain. All gain functions were bounded between [0, 1] and contained no free parameters.

In principle, all gain functions are periodic, such that maximal gain can occur at multiple displacement values. For example, the correlation objective predicts maximal gain both at zero displacement and at integer multiples of the wavelength. However, larger displacements are always associated with larger movement costs. Consequently, an optimal movement can never be larger than the smallest displacement at which maximal gain is achieved under the movement-cost assumption. We therefore implement a saturation beyond this first maximum, which also improved numerical stability. Specifically, gain was saturated beyond one-quarter wavelength for the decorrelation model and one-half wavelength for the correlation and anticorrelation models.

#### Task- and stimulus-driven gain

Gaze behavior could potentially be determined both by the SF that observers are instructed to search for and by the spatial structure of the stimulus itself. We therefore computed a task-related gain using *f*_task_ and a stimulus-related gain using *f*_stim_, the dominant SF of the visual input. These components were combined as

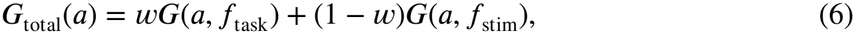

where *w* ∈ [0, 1] determines the relative contribution of task-relevant and stimulus-driven information. Thus, *w* = 1 corresponds to a purely task-driven model, whereas *w* = 0 corresponds to a purely stimulus-driven model. *G* denotes either the correlation, decorrelation or anticorrelation gain function. Arguably, it would also make sense to include a dependence on stimulus contrast, but we exclude this here for simplicity, and because our empirical findings on the relationship between saccade amplitude and contrast were uncertain.

#### Movement cost

We assume that larger eye movements are associated with greater costs [55, 56], which we further assume to be quadratic [68, 69],

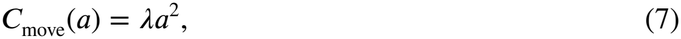

where *λ* is a free parameter which scales the cost associated with larger eye movements.

#### Optimal amplitude

Together, the utility associated with a saccade of amplitude *a* was given by

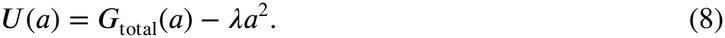

In other words, the sensory gain of a saccade of a given amplitude (determined by stimulus, task and gain function) is opposed by the cost of making a saccade of that amplitude. Finally, the model-predicted optimal amplitude was obtained by evaluating the utility over the range of possible saccade amplitudes and selecting the amplitude that maximized utility across all conditions:

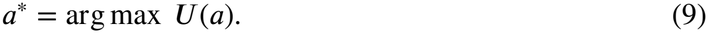

#### Probabilistic model of saccade amplitudes

Because saccade amplitudes were variable even under identical stimulus conditions, we modelled the empirical amplitude distribution probabilistically rather than assuming that observers always generated the exact optimal amplitude. Amplitudes were assumed to follow a log-normal distribution [30] centered on the model-predicted optimum,

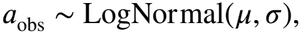

with the location parameter determined by the predicted optimal amplitude and *σ* describing residual variability. This probabilistic component allowed the model to account for the observed spread of amplitudes while retaining a single deterministic optimum for each condition. For the present model, we fixed the shift parameter of the log-normal distribution at zero, although it could be introduced in future extensions to account for, for example, a minimum saccade amplitude.

#### Parameter estimation

Model parameters were estimated globally rather than separately for individual experimental conditions. For the population-level analysis, a single parameter set was fitted jointly to the complete dataset. For the observer-level analysis, a separate parameter set was fitted for each observer using all of their conditions simultaneously. Thus, parameters were never estimated independently for task, stimulus SF, or contrast conditions. Each candidate model was therefore required to account for the full pattern of condition-dependent saccade amplitudes.

The fitted parameters comprised the movement-cost parameter *λ*, the relative weighting of task- and stimulus-dependent gain *w*, and trial-by-trial variability in saccade amplitudes *σ*. Each parameter was constrained to a predefined range: *w* ∈ [0, 1], *λ* ∈ [0, 0.1], and *σ* ∈ [10^−5^, 1000]. Model fitting was performed by maximizing the likelihood of the observed saccade-amplitude distributions. To reduce the risk of convergence to local optima, we used a hybrid optimization procedure, combining global optimization by differential evolution with subsequent local refinement using the Nelder-Mead (Simplex) algorithm. Each model was fitted 10 times, both at the population level and separately for each observer, using different initializations.

We fitted three candidate models with the previously mentioned differences in sensory gain: correlation, decorrelation, and anticorrelation. In addition, we tested two restricted variants of the anticorrelation model, in which the relative weighting parameter was fixed to *w* = 1 (task-only model) or *w* = 0 (stimulus-only model). Using the resulting parameter estimates, we generated predictions across all experimental conditions to assess how well each model accounted for the effects of task-relevant SF, stimulus contrast, and stimulus structure on saccade amplitude.

### Goodness-of-fit

To assess the goodness of fit of our models, we compared their performance to that of a saturated model. For each observer and task, the saturated model consisted of the best-fitting log-normal distribution to the empirical saccade-amplitude data. It therefore represents the best fit that can be achieved under our assumption that saccade amplitudes follow a log-normal distribution. The saturated model contains six free parameters fit to the data (and would require three additional parameters for every target SF), compared to the candidate model(s) with only three. We quantified goodness of fit using the deviance, calculated as twice the difference between the log-likelihood of the saturated model and that of the model being evaluated. Lower deviance values indicate a closer fit to the empirical data, with a value of zero indicating that the model fits as well as the saturated model.

## Author contributions

L. S. designed the study, performed the experiments, analyzed the data and implemented the computational modeling; L. S. and T. W. wrote the manuscript. All authors contributed to the interpretation of the results and approved the final manuscript.

## AI usage disclosure

ChatGPT 5 was used to assist in code improvements, code documentation, and copy editing of the manuscript. It was also used to generate Figure 1D. All generated outputs were reviewed, modified as necessary, and verified by the authors, who take full responsibility for the final content.

## Acknowledgments

This work was supported by the Deutsche Forschungsgemeinschaft (German Research Foundation, DFG) under Germany’s Excellence Strategy (EXC 3066/1 “The Adaptive Mind”, Project No. 533717223). This work was co-funded by the European Union (ERC, SEGMENT, 101086774). Views and opinions expressed are, however, those of the author(s) only and do not necessarily reflect those of the European Union or the European Research Council. Neither the European Union nor the granting authority can be held responsible for them. We thank the members of AG Perception (especially Lars Reining), AG Neural Information Processing (especially Tobias Thomas), and Martin Rolfs for helpful discussions and feedback.

## Supplementary material

**Figure S1:**
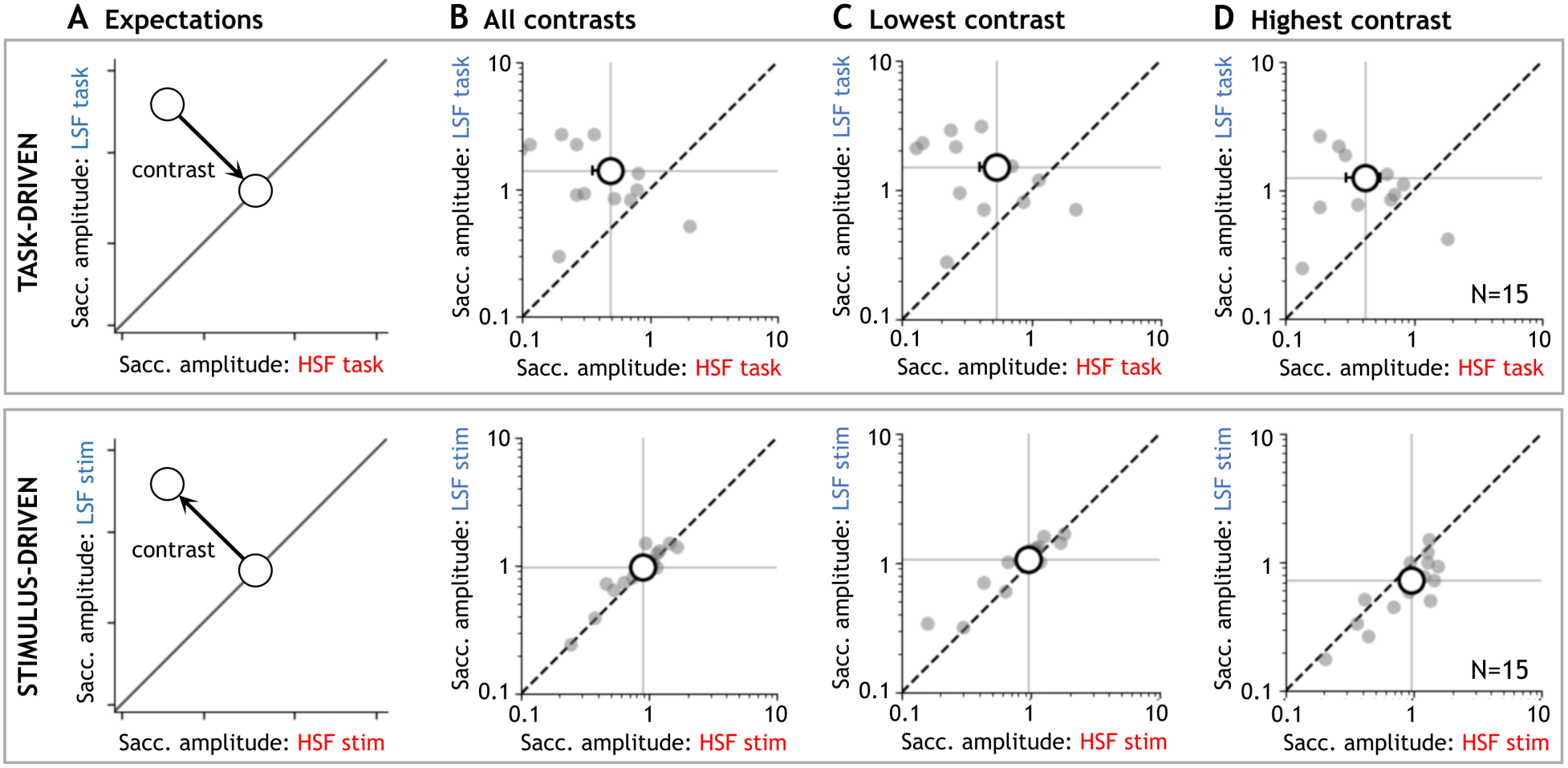
Task and stimulus effects on gaze behavior across grating contrasts. (A) A task-driven strategy predicts larger saccades when searching for low spatial frequencies (SF), irrespective of the currently presented stimulus. Conversely, a stimulus-driven strategy predicts larger saccades whenever a low SF grating is present, particularly at high contrast. (B) Group results across all contrasts. Observers made larger and more frequent saccades when searching for low SFs (top panels), whereas saccade amplitudes were largely unaffected by the spatial frequency of the presented stimulus (bottom panels). (C) Same as (B), but for the lowest grating contrast. Task-dependent differences in gaze behavior were particularly pronounced under these conditions. (D) Same as (B), but for the highest grating contrast. Task-dependent differences were less pronounced, whereas small stimulus-dependent effects were observed in the opposite direction to that predicted by a stimulus-driven strategy. Across contrast levels, gaze behavior was consistently dominated by task demands, with little evidence for stimulus-driven adjustments. Panels show individual observer means; white circles indicate the group mean ± s.e.m.

**Figure S2:**
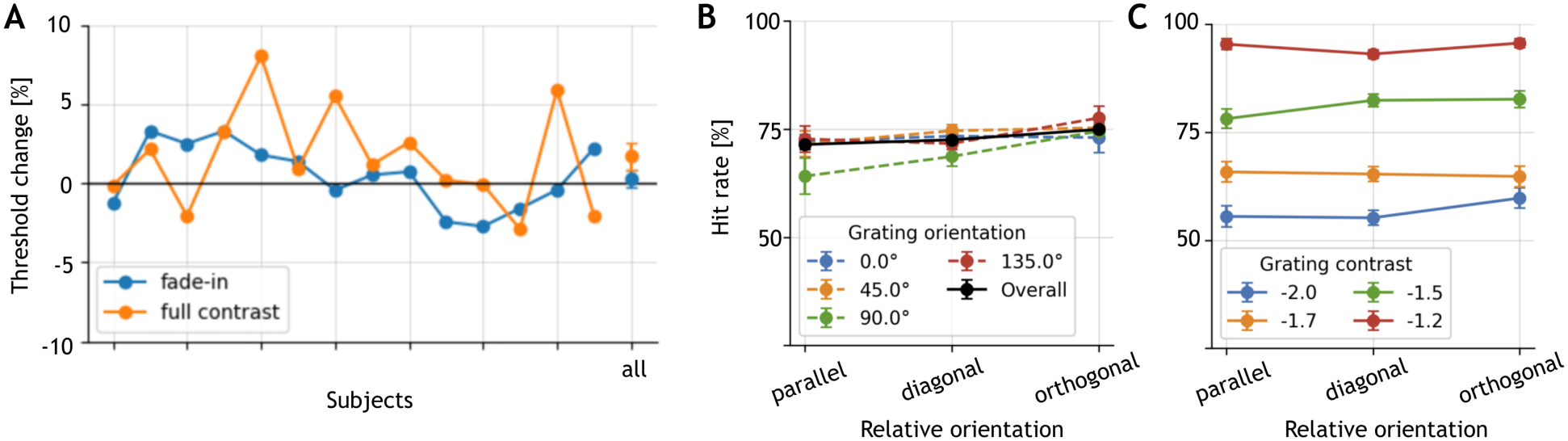
Relationship between saccades and perceptual performance. (A) Change of perceptual threshold in trials where a saccade was made in the LSF task. During the interval in which the stimulus was presented at maximum contrast, saccades were consistently associated with higher thresholds (lower performance), whereas the relationship was more variable during the preceding contrast-ramping interval. (B) Relationship between relative saccade orientation and perceptual performance. Performance was slightly higher for saccades oriented orthogonally to the grating than for saccades oriented parallel to it, though this difference is not statistically significant. (C) This orientation-dependent effect was less consistent when examined within individual contrast levels (log contrast is shown), indicating that the overall relationship is closely related to stimulus contrast.

**Figure S3:**
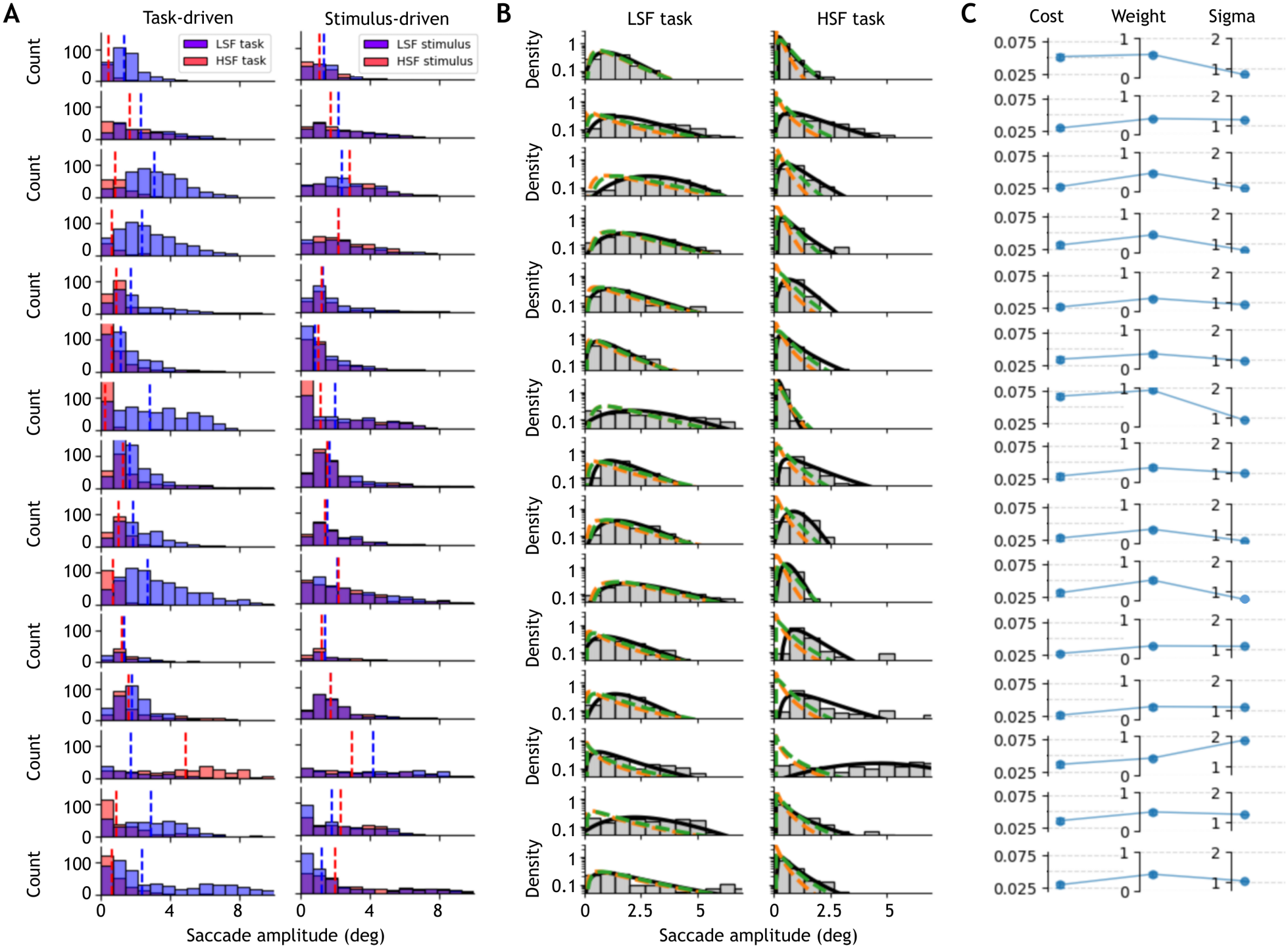
Empirical and modeling results for individual participants. (A) Distributions of mean saccade amplitudes per trial (including trials with zero-amplitude saccades) for the two tasks and stimulus conditions. All but one participant showed a task-related difference in mean saccade amplitude. Some participants also showed differences between stimulus conditions; however, these effects were more variable across participants, consistent with the absence of a systematic stimulus effect at the group level. Dashed lines indicate the means. (B) Distributions of saccade amplitudes (excluding zero-amplitude saccades) for the LSF and HSF tasks, used for model fitting, together with the corresponding predictions of the saturated model (black curves), anticorrelation model (green curves), and decorrelation model (orange curves) for each participant. (C) Corresponding parameter estimates for the anticorrelation model for each participant across 10 independent model fits. Parameters describe movement cost, the relative weighting of task- and stimulus-dependent gain, and variability around the optimal saccade amplitude.

## Footnotes

1 Note that the dominant stimulus SF is the center frequency of the noise (1 cpd).

